# Structural phylogenies of aminoacyl-tRNA synthetases illuminate their ancestral properties

**DOI:** 10.64898/2026.12.14.774044

**Authors:** Aleksandar Radakovic, Joseph W. Thornton

## Abstract

Aminoacyl-tRNA synthetases (aaRS) are essential enzymes that define the genetic code. Resolving and rooting their phylogenetic relationships would clarify our understanding of the evolution of the code. aaRS phylogenetics has been hindered to date by very low sequence conservation, resulting in ambiguous alignments and conflicting topologies with low statistical support and very long branches between paralogs. Additionally, the genetic code may not have been complete during early aaRS evolution, potentially violating the assumptions of most phylogenetic models. Here, we sidestepped these barriers by using 3Di structural characters instead of amino acids for alignment and phylogenetic analysis of both classes of aaRS proteins. This approach enabled us to rapidly and accurately align the catalytic domains of both aaRS classes without elaborate or subjective alignment procedures. Inference of maximum likelihood phylogenies using the 3Di alignments yielded phylogenies that resolved most relationships with strong support and moderate branch lengths. By incorporating biophysical considerations that imply intrinsic polarity for some functional and structural characters, we provide plausible root(s) for both aaRS phylogenies. We speculate that the first protein aaRSs may have evolved at a time when ribozyme aaRSs defined a primordial genetic code that lacked aliphatic, uncharged amino acids, which were added when the first protein aaRSs evolved.

## Introduction

Aminoacyl-tRNA synthetases (aaRS) charge amino acids onto cognate tRNAs, thus defining and deciphering the genetic code that is nearly universal across all extant life^1,2^. There are two classes of aaRS based on features of their catalytic domain^3–5^. Class I aaRS contain a modified Rossmann fold, share short sequence motifs HIGH and KMSKS, and primarily charge the 2′-hydroxyl of tRNA^3,6–8^. Class II aaRS are characterized by six anti-parallel beta strands, contain three other characteristic sequence motifs, and, except for PheRS, charge the 3′-hydroxyl of tRNA^3,8,9^. These observations establish the homology of aaRS enzymes within each class^10,11^.

Resolving phylogenetic relationships among the aaRS enzymes in each class could help to illuminate how the code and its machinery evolved. But three fundamental challenges have impeded aaRS phylogenetic inference: extreme sequence divergence among paralogs within each class except at a small number of sites, extensive structural variation caused by insertion/deletion of secondary structural elements, and uncertainty about the completeness of the genetic code at each historical node in the phylogeny. As a result of sequence and structural divergence, alignments -- even those curated with expert attention to structure -- are ambiguous, and phylogenetic signal is weak even at the unambiguously aligned sites, leaving phylogenies with unresolved or poorly supported relationships^12,13^. The most recent aaRS phylogenetics campaign leveraged advances in protein structure prediction to curate a structure-informed alignment of sequences in each class, followed by Bayesian phylogenetic inference^14^. However, the branches between the early gene duplication nodes were long and the splits had low posterior probabilities, so the relationships that are crucial for understanding the code’s evolution remain uncertain. Another confounding factor is the active role of aaRS enzymes in establishing the genetic code during history. At the early gene duplication nodes, most of the specific aaRS paralogs had not yet evolved, so it is not clear how these ancient enzymes themselves could have been encoded. This puzzle poses a problem for phylogenetic inference, because most evolutionary models assume a complete and stationary repertoire of 20 amino acids across an entire tree, implying gross model violation. Although evolutionary models with reduced amino acid sets have been proposed for aaRS, it is unclear what amino acids should be excluded at what points in the phylogeny^15^.

Phylogenetics of protein families with low sequence conservation has recently been invigorated by advances in structure prediction and structure encoding. Structure evolves more slowly than sequence^16,17^, so difficult phylogenetic problems can be tractable in the structural dimension^18,19^. Formal use of structure for phylogenetics at scale was limited by the number of experimentally solved structures^20^, the ambiguity of coding structural features as phylogenetic characters, and by the computational efficiency of structural aligners^21^. These bottlenecks have been recently addressed by the development of Alphafold^22^ and Foldseek^23^. Alphafold allows structures to be rapidly predicted from sequence alone, and Foldseek provides an alphabet to represent each structure as a string of “3Di” characters, which encode the structural context of each residue in the protein as one of twenty letters. 3Di characters can be aligned and used for phylogenetic inference by feeding them into existing sequence-based pipelines, opening the door to scalable structural phylogenetics^19,24–26^. 3Di phylogenetics has been used to resolve relationships among pre-Last Universal Common Ancestor (LUCA) paralogs, demonstrating its utility for phylogenetic problems that have been difficult using divergent amino acid sequence alignments^25^. An additional advantage of using 3Di characters for aaRS phylogenetics is that they are independent from amino acid identities, effectively sidestepping the need for reduced amino acid models. Because 3Di-based phylogenetics is a recent development, its accuracy under various conditions has not been thoroughly benchmarked. Nevertheless, this approach may allow resolution of questions about very ancient protein evolution that are inaccessible to traditional sequence-based phylogenetics.

Here, we report on the 3Di alignments for each aaRS class and substantial improvements in the resolution of phylogenies inferred from them. By incorporating biophysical principles of protein evolution into the interpretation of these phylogenies, we suggest plausible roots for both aaRS classes, which in turn implies plausible ancestral amino acid substrates and tRNA recognition modes at the earliest nodes. These results suggest a possible scenario for the initial emergence and diversification of aaRS proteins and the role of these events in establishing the genetic code.

## Results

### Alignment of class I and II aaRS

To generate a 3Di structural alignment of each aaRS class, we established a simple pipeline (see also Methods). We first gathered aaRS amino acid sequences by blasting the Swiss-Prot database and a custom database of proposed early-diverging archaeal^27^ and bacterial^28^ taxa. To achieve a dataset of tractable size, we filtered sequences using a 50% sequence identity threshold in CD-HIT^29^; this yielded 1,034 class I and 738 class II homologs. We then used colabfold^30^ to predict the structure of each amino acid sequence, and Foldseek^23^ to infer their 3Di encodings. All 3Di sequences in each class were then aligned in a single step using MAFFT L-INS-I^31^ and the 3Di exchange penalty matrix^23^ (**Figure 1A**). We also aligned the amino acids of these same proteins using MAFFT L-INS-I.

**Figure 1.**
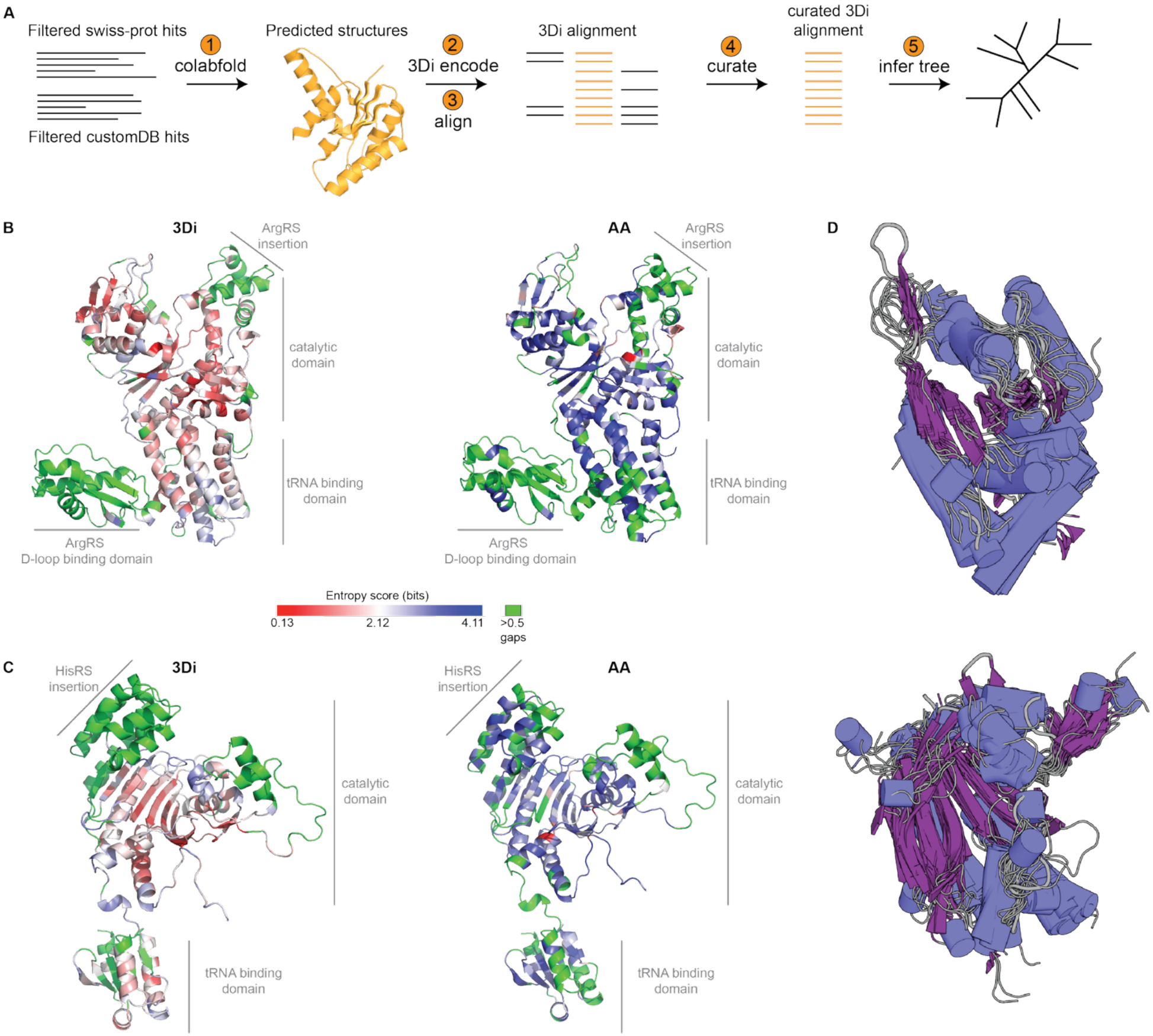
A simple structural phylogenetics workflow enables fast and accurate alignment of aaRS paralogs. **(A)** Pipeline for structural phylogenetic inference. Filtered Swiss-Prot and custom database (see Methods) sequence hits (1) are submitted to colabfold structure prediction, (2) 3Di-encoded using Foldseek, and (3) their 3Di characters are aligned using mafft-linsi and the 3Di penalty matrix. The alignment is (4) manually curated and used to (5) infer a phylogenetic tree using the general 3Di substitution matrix. **(B)** Per-site Shannon entropy score in bits mapped onto a predicted ArgRS structure for the 3Di (left) and amino acid (AA) (right) alignments of class I aaRS. The entropy was calculated on alignments prior to their curation. Residues are colored on a red-to-blue spectrum from low (0.13 bits) to high (4.11 bits) entropy, and green indicates positions with >0.5 fraction of gaps. The lowest entropy sites in the 3Di alignment correspond to known structurally and functionally important sites, while these same sites in the AA alignment are poorly aligned. **(C)** Same as **(B)** except entropy for the class II alignment is mapped onto HisRS. **(D)** Predicted structures of sequences in the subsets of the curated Class I (top) and Class II (bottom) alignments (see Figure S1), trimmed to the subsets of curated regions, and superimposed using the alignment as the residue correspondence. Helices are shown in slate and β-strands in violetpurple; loops are shown in gray.

The alignments of 3Di structural characters in both classes displayed a high level of conservation throughout the catalytic domain and to some extent in the tRNA-binding domain, measured as the per-site sequence entropy in each alignment, with the exception of structural elements inserted in particular paralogs (**Figure 1B,C left**). In contrast, the alignments of amino acids displayed high entropy across the entire structure, except for a small number of sites in functionally constrained sequences, such as HIGH and KMSKS, and motifs I-III. Compared to the 3di alignment, the amino acid alignment contained a larger fraction of sites within the catalytic domain that could not be aligned at all (**Figure 1B,C right**).

To facilitate phylogenetic analysis, we curated the 3Di alignment to remove lineage-specific indels that are not informative for resolving among-paralog phylogenetic relationships. Specifically, we culled from the alignment all sites at which non-gap characters are present in only a single aaRS paralog. We also identified minor regions of misalignment that we corrected manually (see Methods). These curated alignments align as homologous all sites in the signature catalytic domain folds of both class I and II and show a high degree of character conservation, with relatively low entropy across the alignment (**Figure 1D, Figures S1-2**).

We also created an amino acid alignment corresponding to the 3Di alignment by introducing all gaps from the 3Di alignment into the amino acid sequences and curating it as described above. The resulting alignment has very low conservation, and as a result alternative alignments are plausible, as shown in **Figure S1**. Compared to the alignment of 3Di characters, this 3Di-enforced alignment of amino acid characters has very high per-site entropy, demonstrating the lack of conservation and loss of phylogenetic signal in the amino acids compared to the structural characters, even when structural information is used to produce a credible alignment (**Figure S2**). Enforcement of the 3Di alignment onto amino acid sequences did not perfectly align the conserved KMSKS motif (**Figure S1A**), so we realigned this region only in the amino acid alignment using MAFFT prior to phylogenetic inference.

### Phylogenetic inference of class I and II aaRS

We used Modelfinder^32^ to identify the best-fit model for each alignment but enforced use of the general 3Di substitution matrix^25^ for the 3Di characters. We then inferred the maximum likelihood phylogeny for each using RaxML-NG^33^ and reoptimized it with IQ-Tree 2 (ref^34^). We characterized branch supports using transfer bootstrap estimates^35^ (TBE, at least 250 bootstrap replicates each) and SH-aLRT^36,37^ (10,000 replicates). We chose TBE because of its demonstrated utility for deep phylogenies and robustness to rogue taxa, and SH-aLRT due to its direct relationship to the maximum likelihood criterion and ease of computation.

#### Class I aaRS phylogenies

The maximum likelihood phylogeny inferred using the curated 3Di alignment of class I aaRS catalytic domains displayed reasonable branch lengths, expressed in 3Di substitutions per site, and excellent statistical support overall (**Figure 2A**). Orthologous aaRS cluster together to form paralog groups, consistent with potential monophyly, and we confidently resolve the large group containing Arg, Met, Cys, Leu, Val, and IleRS from the group containing Tyr, Trp, Glu/Gln, and LysRS-I, as well as the relationships within the former but not the latter group. The phylogeny additionally separates the aaRS recognizing aliphatic, hydrophobic amino acids (Cys, Met, Leu, Ile, and Val) from the ones recognizing hydrophilic (Arg, Lys, Glu, and Gln) and aromatic (Tyr and Trp) amino acids. The phylogeny based on the 3Di-guided amino acid alignment, reproduced the 3Di phylogeny relatively well but with much longer branches (∼2 to 4-fold longer) and lower support (**Figure 2B**). The two disagreements between this and the 3Di phylogeny were a switch between CysRS and ArgRS branches and the migration of the LysRS-I branch to be sister to the Tyr/TrpRS group. Both changes were poorly supported and involved long branches, suggesting topological error and underscoring the uncertainty of the amino acid phylogeny.

**Figure 2.**
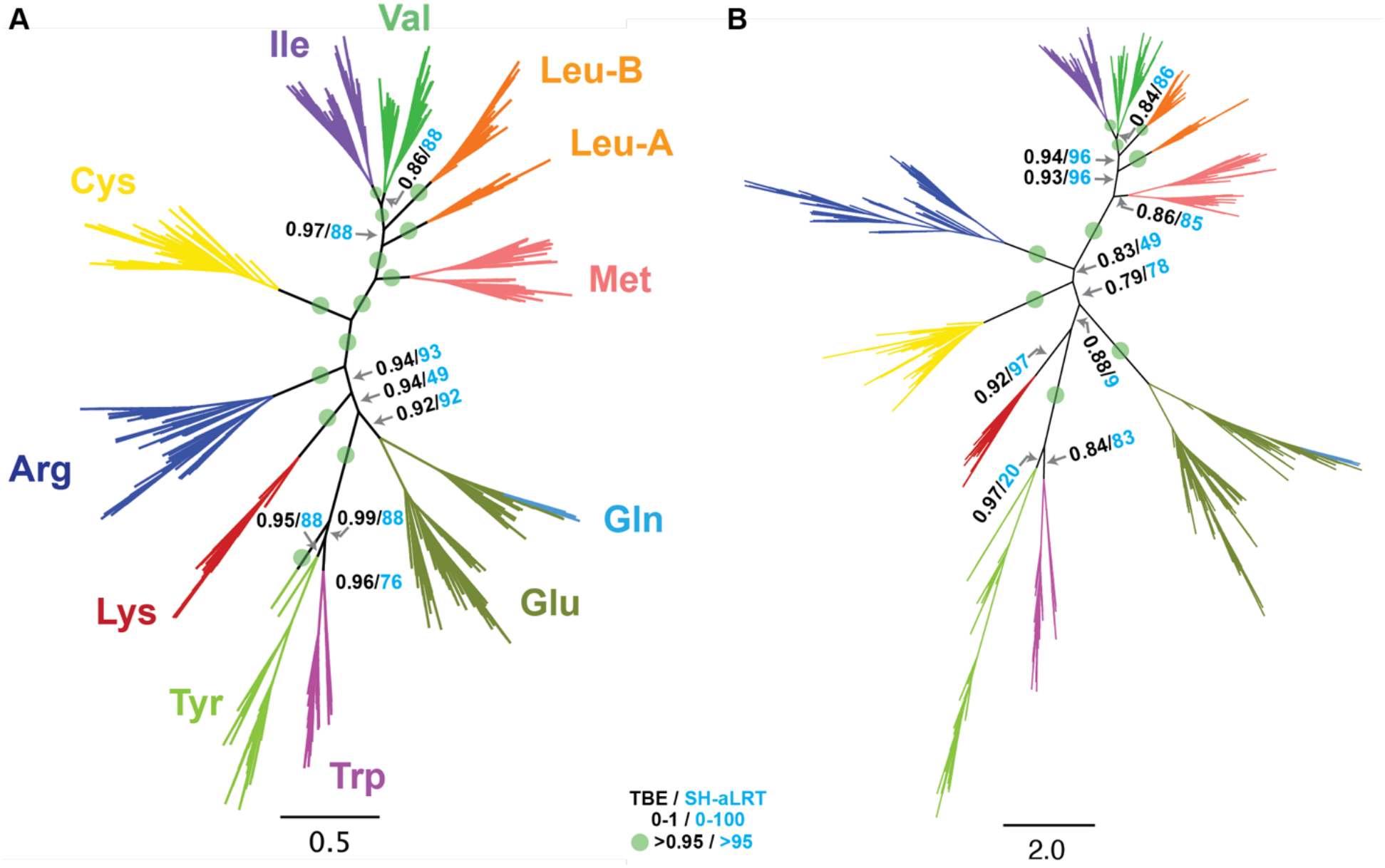
Phylogenetic reconstruction of the class I aaRS using 3Di and amino acid characters. **(A)** Maximum likelihood phylogeny inferred from the 3Di structural alignment of the class I aaRS catalytic domain using the general 3Di substitution matrix. The scale bar is in substitution/site units. Branch supports (transfer bootstrap estimate TBE and SH-aLRT) are displayed for the key internode branches; branches labeled with a green circle have >0.95 TBE and >95 SH-aLRT support. **(B)** Same as (A) except the phylogeny was inferred from the amino acid alignment. The amino acid alignment was matched to the 3Di alignment and curated according to the 3Di alignment. The best-fitting evolutionary model was selected using the Modelfinder algorithm.

The exceptions to the potential monophyletic paralog groups are LeuRS and TyrRS. LeuRS comprises a group that is composed entirely of archaeal sequences (LeuRS-A), and a group that contains mostly bacterial sequences with some archaeal ones (LeuRS-B). The separation of these two groups is well supported across all our phylogenies. The reasonably supported TyrRS group that clusters with TrpRS is potentially explained as a structural character artifact due to the deletion of a loop in the 3 basally branching archaeal TyrRS. The absence of the loop changed the 3Di encoding of residues around it and pulled them closer to TrpRS, which also lack this loop (**Figure S3**). The 3Di-guided amino acid phylogeny, which should not be as susceptible to structural artifacts, separates TyrRS and TrpRS into respective paralogous clusters, albeit with weak support (**Figure 2B**). This suggests a general reason to be cautious about 3Di phylogenies.

The tRNA binding domains that are shared among some but not all paralogs may contain information for further resolving relationships within those subgroups. Cys, Arg, Ile, Met, Val, and LeuRS share a homologous anticodon binding domain dubbed CRIMVL; Tyr and TrpRS share a homologous YW domain; and bacterial GluRS and LysRS-I share a homologous EK domain (archaeal GluRS and GlnRS contain an anticodon binding domain without clear homology to any other class I domains and was thus not used)^38,39^. We found that our phylogeny confidently separates the paralogs containing the CRIMVL domain from the ones containing the EK and YW domains, consistent with the parsimonious scenario of tRNA binding domain gains and losses. We then separately aligned the 3Di characters of each of the homologous domain, concatenated their alignments to the catalytic domain alignment, and inferred a maximum likelihood structural phylogeny using partitioned analysis. The topology remained the same as for just the catalytic domain alignment with the SH-aLRT support values slightly increasing, bolstering our resolution of the relationships among paralogs that share the respective tRNA binding domains (**Figure S4**).

#### Class II aaRS phylogenies

Similarly to the class I phylogeny, the class II aaRS 3Di catalytic domain phylogeny had reasonable branch lengths, high statistical support overall, and mostly defined paralog clusters (**Figure 3A**). The phylogeny resolved certain groups of paralogs that recognize biochemically similar amino acid substrates: Ala and GlyRS-B (small amino acids), Asp/Asn/LysRS-II (charged amino acids), Ser/Thr/ProRS (small, polar amino acids), all formed well-defined groups. Other groups were less biochemically intuitive, with HisRS grouping with aaRS recognizing small and polar amino acids, and Sep and PylRS grouping with PheRS. Relationships within these groups were reasonably resolved, except for the Asp/Asn/LysRS-II group. This group contains many short branches within it and is connected to the rest of the tree with a relatively long branch, representing a phylogenetic scenario that is challenging to resolve using 3Di characters. We recovered a single SerRS cluster, implying a single origin for the two divergent SerRS homologs, one of which is only present in limited archaeal taxa, albeit with poor SH-aLRT support. GlyRS polyphyly, implying multiple independent GlyRS origins, is recovered with strong support. The phylogeny based on the 3Di-guided amino acid alignment did not alter the large paralog groups, but the relationships within those groups were generally incongruent between it and the 3Di phylogeny (**Figure 3B**). Most changes on the amino acid phylogeny were weakly supported and had long branches, again underscoring the uncertainty of the amino acid-based aaRS phylogenies.

**Figure 3.**
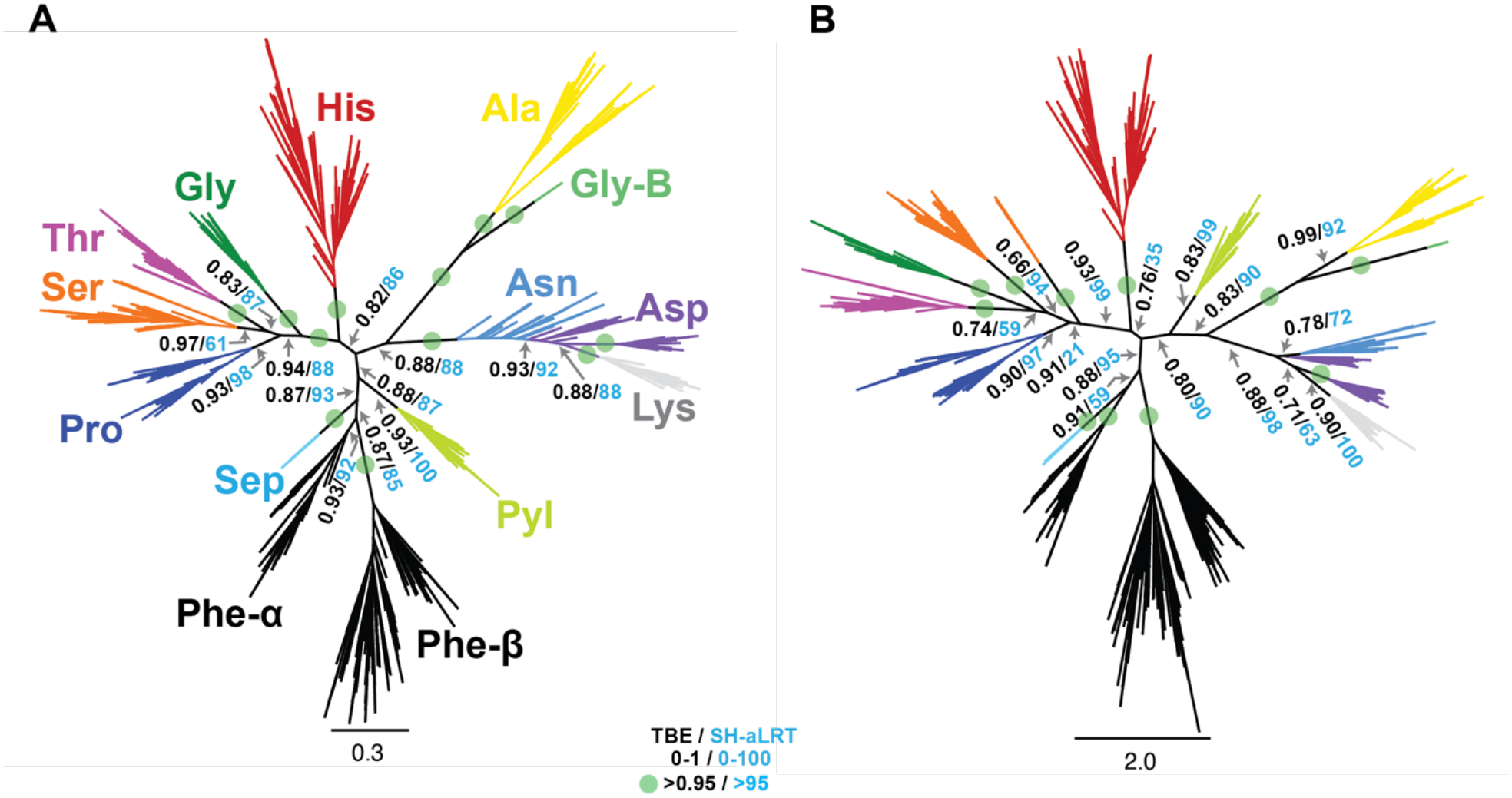
Phylogenetic reconstruction of the class II aaRS using 3Di and amino acid characters. **(A)** Maximum likelihood phylogeny inferred from the 3Di structural alignment of the class II aaRS catalytic domain using the general 3Di substitution matrix. The scale bar is in substitution/site units. Branch supports (transfer bootstrap estimate TBE and SH-aLRT) are displayed for the key internode branches; branches labeled with a green circle have >0.95 TBE and >95 SH-aLRT support. **(B)** Same as (A) except the phylogeny was inferred from the amino acid alignment. The amino acid alignment was matched to the 3Di alignment and curated according to the 3Di alignment. The best-fitting evolutionary model was selected using the Modelfinder algorithm.

Does the 3Di catalytic domain phylogeny separate aaRS groups that share a homologous tRNA binding domain from the ones that don’t? Ala and GlyRS-B share a homologous ancient tRNA latch (ATL) domain^40^, which helps the aaRS bind the acceptor stem of tRNA^41^, further supporting their grouping in our catalytic domain phylogenies. Our phylogeny groups together the DKN-RS and the HGPT-RS, each of which shares a homologous tRNA-binding domain^38^.

We next added 3Di alignments of the DKN and HGPT domains to the catalytic domain alignment and inferred a maximum likelihood phylogeny using partitioned analysis. However, this procedure did not further resolve each respective multi-paralog group, and it weakened the support for our arrangement within the HGPT group (**Figure S5**). The topology of the 3Di HGPT domain phylogeny on its own agreed with our catalytic domain topology of this group, but we observed that several sequences broke the defined clusters of His, Pro, and GlyRS, explaining why the inclusion of this alignment along with the catalytic domain one weakened support for our arrangement (**Figure S6)**. Overall, the 3Di catalytic domain phylogeny of class II aaRS is coherent with a parsimonious tRNA binding domain gain and loss scenario, further supporting our general topology.

### Plausible roots of class I and II aaRS phylogenies and their ancestral characteristics

Rooting aaRS phylogenies is crucial for polarizing the direction of evolutionary change and providing insights into ancestral aaRS functions. Outgroup rooting is not possible for class II because there are no universally conserved proteins that share the same fold^13^. HUP domain-containing proteins have been used to root class I phylogenies, but evidence that establishes them as an outgroup and not a derived ingroup is missing^13,42,43^. Both midpoint and minimal ancestor deviation rely on approximately equal rates of evolution in all lineages, which is clearly violated in both class I and II phylogenies (**Figures 2 and 3**)^44,45^. Non-reversible evolutionary models^46,47^, which root trees based on asymmetric direction of substitutions, assume stationary amino acid frequencies, an assumption that is difficult to justify given the divergence of aaRS and the uncertainty of a complete genetic code across their trees.

Paralog rooting and reconciliation, which have been used for rooting paralogs diverging before the LUCA, rule out most possible rootings on our trees, but this still leaves several possible roots that are consistent with pre-LUCA duplications. In the absence of an outgroup and justifiable model-based rooting procedures, we sought to identify homologous characters that are shared by some but not all paralogs in each class and whose direction of transformation can be polarized using biophysical reasoning. Rooting the tree on any branch would imply specific scenarios of gains and/or losses of the homologous characters. We weighed how problematic a gain or loss of a character is given well-established biophysical principles of protein structure and function.

#### Class I aaRS phylogeny rooting

We searched for major structural and mechanistic features shared by at least two but not all paralogs and considered if there is a biophysically justifiable polarity to their gains or losses on the phylogeny. The list of such features that we treat as phylogenetic characters includes previously described structural elements^14^, tRNA binding domains^38^, dimerization of Tyr and TrpRS, and dependence of the adenylation reaction on tRNA^48^ (**Figure S7A**). Here, we focus on two potentially informative characters but see Supplementary Information for a discussion on each character. MLIV-RS share a structural feature CP2, consisting of an antiparallel two-helix bundle that covers a hydrophobic patch on the catalytic domain of these paralogs (**Figure 4A,B**). The scenario for the gain of this module involves an insertion into the MLIV-RS ancestral gene, followed by intramolecular interaction between CP2 and the proximal catalytic domain. This interaction would provide a buried interface that would intrinsically drift toward increasing hydrophobicity due to the propensity of the mutational process toward hydrophobic amino acids^49,50^. Indeed, quantifying the fraction of hydrophobic residues (CFILMVW) in the buried interface across multiple MLIV-RS structures, we found that this interface is more hydrophobic than the surface exposed portions of the protein (**Figure 4B**). The loss of CP2 necessitates either exposing a hydrophobic patch, making the protein unstable, or multiple reversions to polar amino acids, a path that is not favored by the mutational process. This irreversible gain of a hydrophobic interface is an example of a hydrophobic ratchet, a well-established biophysical mechanism that entrenches protein interfaces^49^, providing strong evidence that the root cannot be placed within the MLIV-RS group because such a root would require loss of CP2.

**Figure 4.**
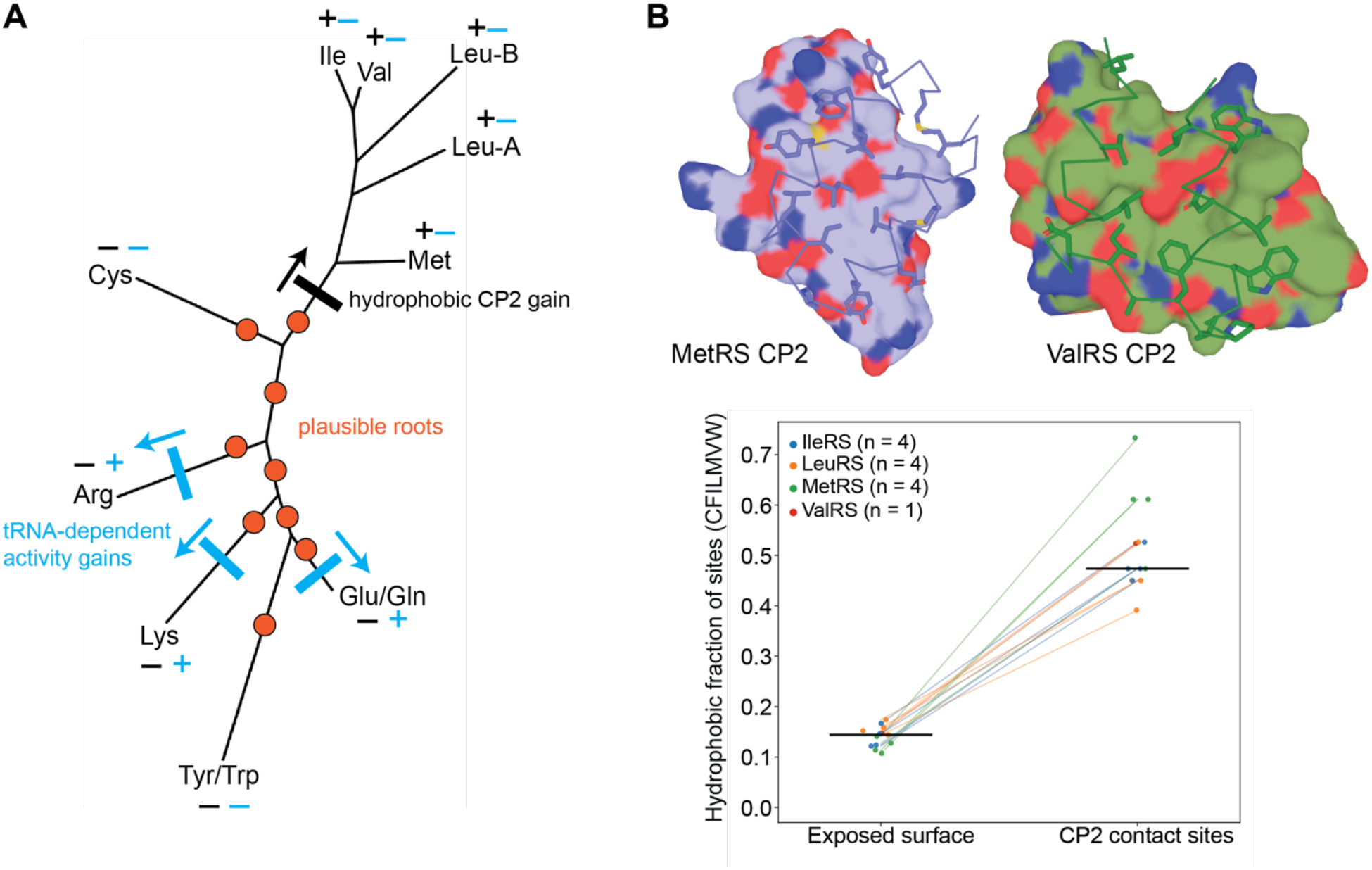
Rooting the class I aaRS tree using gains or losses of shared structural and functional elements. **(A)** Unrooted structural phylogeny of the class I aaRS catalytic domain. Bars mark changes of shared structural and functional elements. The direction of change is indicated by the arrow above each bar. Orange circles indicate plausible root positions. **(B)** Antiparallel two-helix bundle CP2 buries a hydrophobic surface. Top: surface representations of the hydrophobic patches of MetRS (pdb: 1A8H) and ValRS (pdb: 1GAX) buried by CP2 shown as a wire with side chains making contacts shown as sticks. Bottom: hydrophobic fraction (CFILMVW) of sites on the exposed surface and at CP2 contact sites, in structures of IleRS (n = 4), LeuRS (n = 4), MetRS (n = 4), and ValRS (n = 1) (pdbs in Table S3). Each line connects the two values from one structure, and black bars show medians. Exposed surface sites are residues with relative solvent-accessible surface area (SASA) of > 20% of their Gly-X-Gly maximum. CP2 contact sites are CP2 residues whose SASA falls by > 10% when they are placed in the rest of the chain.

We next considered tRNA-dependent aminoacyl adenylate formation in RKEQ-RS paralogs (**Figure 4A**). The mechanism of this dependence varies, suggesting three independent origins^48,51–55^. Such a scenario does not exclude any rootings, but it bears on the inference of characteristics of the ancestor of class I. Gaining tRNA dependence may be relatively easy and can be envisioned to occur using only neutral steps^56^: the presence of tRNA in the catalytic pocket supplies a 2′,3′-diol that can participate in catalysis, allowing mutations in the pocket that are neutral while the tRNA is bound but become deleterious in its absence. Moreover, a single mutation in human TrpRS can convert it to a tRNA-dependent enzyme, and the mechanism by which this dependence works is again different from the mechanism among RKEQ-RS^57^. The alternative hypothesis is that tRNA dependence is ancestral. This hypothesis requires two independent losses of this character on CMLIV-RS and YW-RS branches and convergence to the same catalytic mechanism in those groups^8,58–61^, an unlikely scenario considering the entropy of the mutational process.

A root on either the TyrRS or the TrpRS branch is implausible because it requires a loss of the dimerization character that is shared between Tyr and TrpRS. The dimerization interface anchors the specificity-determining helix of the catalytic domain (**Figure S8**), the dimers exhibit asymmetric catalysis^62,63^, where the activities of the monomer subunits differ, and the tRNA substrate binds across both subunits^64,65^. The steps required for the loss of this character are loss of the dimer interface, gain of an element that anchors the catalytic pocket, reversion of the asymmetric catalysis mechanism, and a gain of an element that enables a monomer to bind the tRNA. We consider this implausible. The scenario in which Tyr/TrpRS dimerization is derived can occur by neutral steps: the structural element anchoring the catalytic domain helix is lost, exposing an isologous hydrophobic patch that drives dimerization, and the dimer state opens the possibility for mutations that are neutral in the dimer but deleterious in the monomer, making the subunits increasingly interdependent.

In sum, our biophysically grounded logic reduces the number of plausible roots for the class I phylogeny to 9, none of which require explaining losses of structural and functional features whose gain appears biophysically irreversible (**Figure 4A**). The roots imply that most changes in substrate specificity were changes among amino acid substrates with similar biochemical properties, because aaRS for similar amino acids cluster closely together. However, a single change from small to large amino acids or vice versa had to occur, as well as a single change between amino acids with side chains that can form electrostatic interactions and those that do not. The rooting of the phylogeny, however, does not resolve the direction of these two changes.

#### Class II aaRS phylogeny rooting

Among the partially shared structural and mechanistic features of class II aaRS that can be treated as polarizable phylogenetic characters (**Figure S7B**), we focused on the dimerization interfaces that are present in some lineages but absent in others (**Figure 5A**). All class II aaRS except for AlaRS and GlyRS-B, contain an antiparallel sheet element following motif I that is commonly known as the “small interface.”^38^ The small interface of one subunit contributes to homodimerization by burying the isologous small interface on the other subunit. This homodimerization is required for catalysis in all aaRS that contain the small interface^66^. Similarly to our above reasoning for CP2 entrenchment, we expected that this interface burial would result in the accumulation of hydrophobic residues that would otherwise not be tolerated on the protein surface. Consistent with this expectation, we found that the interface contained more hydrophobic residues than the surface exposed portions of the protein (**Figure 5B**). This result aligns with the hydrophobic ratchet^49^ scenario in which an insertion in the ancestral gene generated structural elements that could bury each other, contributing to catalysis by enhancing dimerization and releasing constraint on mutation to hydrophobic residues, which entrenched the hydrophobic interface. Isology amplified the ratchet, because a single mutation to a hydrophobic residue resulted in a total gain of two hydrophobic residues contributing to the interface. The reverse scenario where the small interface was ancestral and lost on the branch to Ala/GlyRS-B is unlikely because it requires a deletion that, in the absence of a new dimerization mechanism, would perturb dimerization that is established as required for catalytic activity among aaRS that dimerize using the small interface. The only roots that avoid the implausible loss of the small interface are on the branch that establishes the Ala/GlyRS-B group and the two branches leading to each paralog in this group.

**Figure 5.**
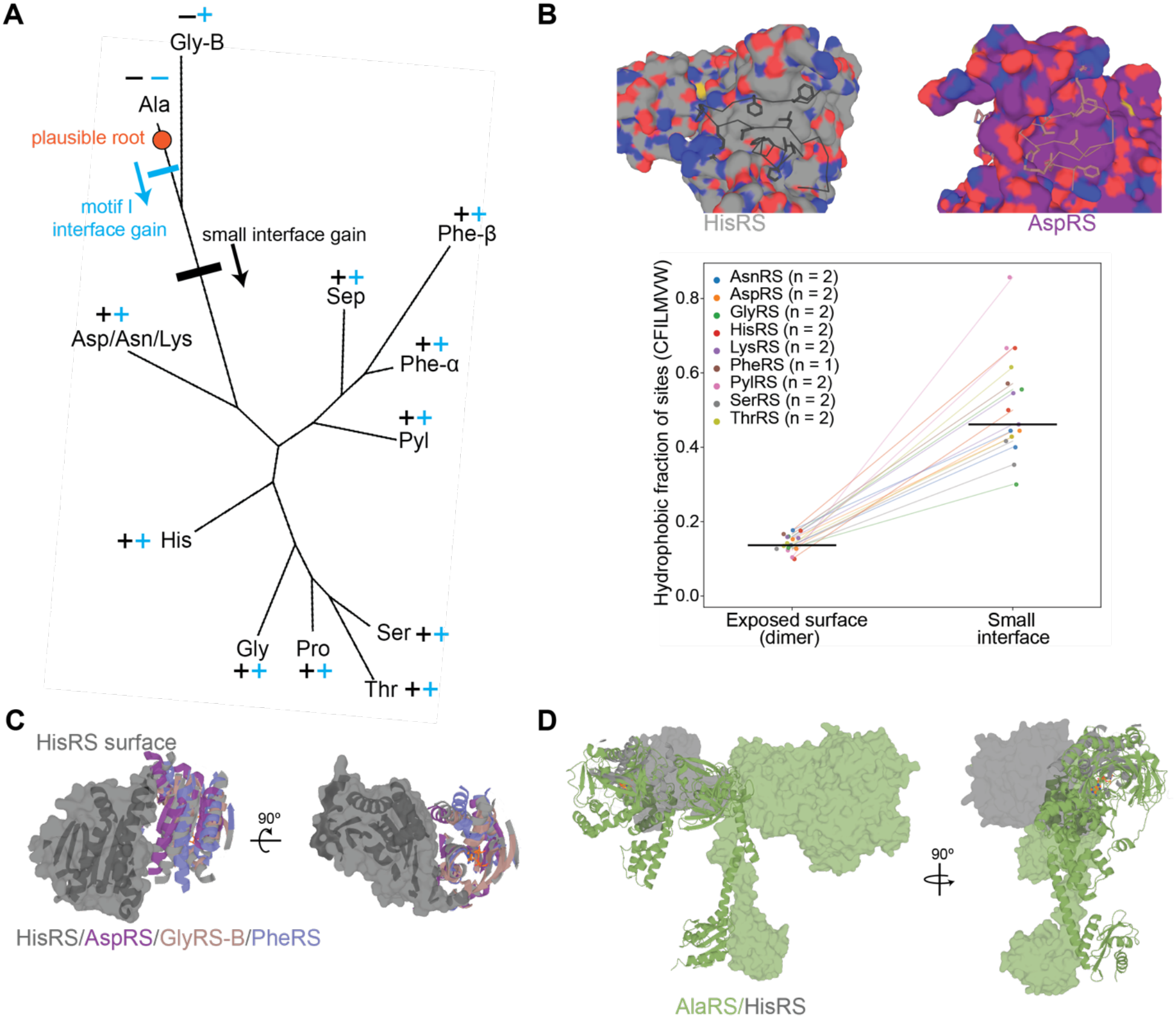
Rooting the class II aaRS tree using gains or losses of shared dimerization elements. **(A)** Unrooted structural phylogeny of the class II aaRS catalytic domain. Bars mark changes of dimerization elements. The direction of change is indicated by the arrow next to each bar. Orange circle indicates a plausible root position. **(B)** The small interface (SI) is hydrophobic. Top: SI region of HisRS (grey; pdb: 4RDX) and AspRS (purple; pdb: 1G51), with one subunit’s SI shown as surface and the other as a wire with side chains making contacts as sticks. Bottom: hydrophobic fraction (CFILMVW) of exposed surface sites in the dimer and of SI sites, for 17 dimeric structures of AsnRS, AspRS, GlyRS, HisRS, LysRS-II, PylRS, SerRS, ThrRS (n = 2 each) and PheRS (n = 1) (pdbs in Table S3). Each line connects the two values from one structure, and black bars show medians. Exposed surface sites are residues with relative solvent-accessible surface area (SASA) of > 20% of their Gly-X-Gly maximum when they are in the dimer. Small interface sites are residues within the SI whose SASA falls by more than 10% in the dimer compared to the monomer. **(C)** The catalytic domain dimer interface is shared among class II enzymes except for AlaRS. The catalytic domain of one HisRS subunit (grey transparent surface with cartoon) is shown with its other subunit (grey) and partner subunits AspRS (purple), GlyRS-B (salmon; pdb: 7EIV), and PheRS (blue; pdb: 2IY5) after superimposing each of the proteins on HisRS using cealign in pymol. His and AMP are shown as sticks in orange. **(D)** AlaRS catalytic domain does not participate in dimerization. AlaRS dimer (green; pdb: 3WQZ) superimposed on the catalytic domain of the HisRS dimer (grey; one subunit is shown as surface, while the other aligned one as cartoon), showing that AlaRS does not use the same surface for dimerization as HisRS. Alanyl-adenylate analog is shown as sticks in orange.

The difference in the overall dimerization mechanism between AlaRS and the rest of class II aaRS corroborates the root inference while focusing it further. All class II paralogs, except for AlaRS, have another dimerization interface that buries motif I of the catalytic domain (**Figure 5C**). The analogous motif I interface in AlaRS is exposed and it is neither part of the dimerization mechanism nor is it buried intramolecularly. Nevertheless, AlaRS still forms a homodimer but using an extended helix element away from the catalytic domain^67^ (**Figure 5D**). The interface that includes motif I is conspicuously close to the catalytic pocket, suggesting that it could be important for the catalysis. Indeed, mutations in this interface that disrupt dimerization of GlyRS-B and AspRS but are not directly involved in catalysis abrogate their activity^68,69^. Further, HisRS displays asymmetric catalysis between the two subunits^70^ suggesting interdependence, and pathogenic Charcot-Marie-Tooth disease mutations in the GlyRS interface disrupt its dimerization and activity^66^. On the other hand, truncation experiments using AlaRS have established that the enzyme retains significant activity even when the dimerization helix is absent and the enzyme is in monomeric form^71^. Together, this evidence suggests that the motif I interface represents a derived character that was functionally entrenched in all class II paralogs except AlaRS. The alternative scenario where the motif I interface is ancestral requires AlaRS to lose it without losing its activity and without a clear analogous interface partner that replaces it. The only root that does not require motif I interface loss is the one placed on the AlaRS branch, reducing the number of plausible roots from 23 to 1 (**Figure 5A**, orange circle).

Our proposed roots for both classes suggest the plausible characteristics of ancestral aaRS (**Figure 6**). The ancestor of class I aaRS was plausibly capable of aminoacyl-adenylate formation in the absence of tRNA. It likely bound tRNA at the anticodon, given that every class I paralog has an anticodon binding domain (**Figure S7A**). If the root lies on the branch between CysRS and MLIV-RS, or on the CysRS branch, the ancestral substrate could have been aliphatic and uncharged. Any other root implies a charged or even aromatic ancestral substrate, but we consider this unlikely. Charged amino acid substrates require a large and charged active site pocket, which is completed only upon tRNA binding. Aromatic substrates seem to require an active site pocket that depends on dimerization. Both tRNA dependence and dimerization are derived characters, implying that the ancestral substrate could not have depended on these. The ancestral substrate most consistent with our biophysical reasoning is therefore aliphatic and uncharged. The ancestor of class II aaRS was plausibly specific for small, uncharged amino acids, given its position on the AlaRS branch. Because AlaRS and GlyRS-B share a homologous ancient tRNA latch (ATL) domain^40^ (**Figure S7B**) that recognizes the acceptor stem of the tRNA, the ancestral protein likely also relied on this mode of tRNA recognition (**Figure 6**). This inference is attractive considering the proposed operational genetic code whereby the sequence of the acceptor stem and not the anticodon specified amino acid charging^72^.

**Figure 6.**
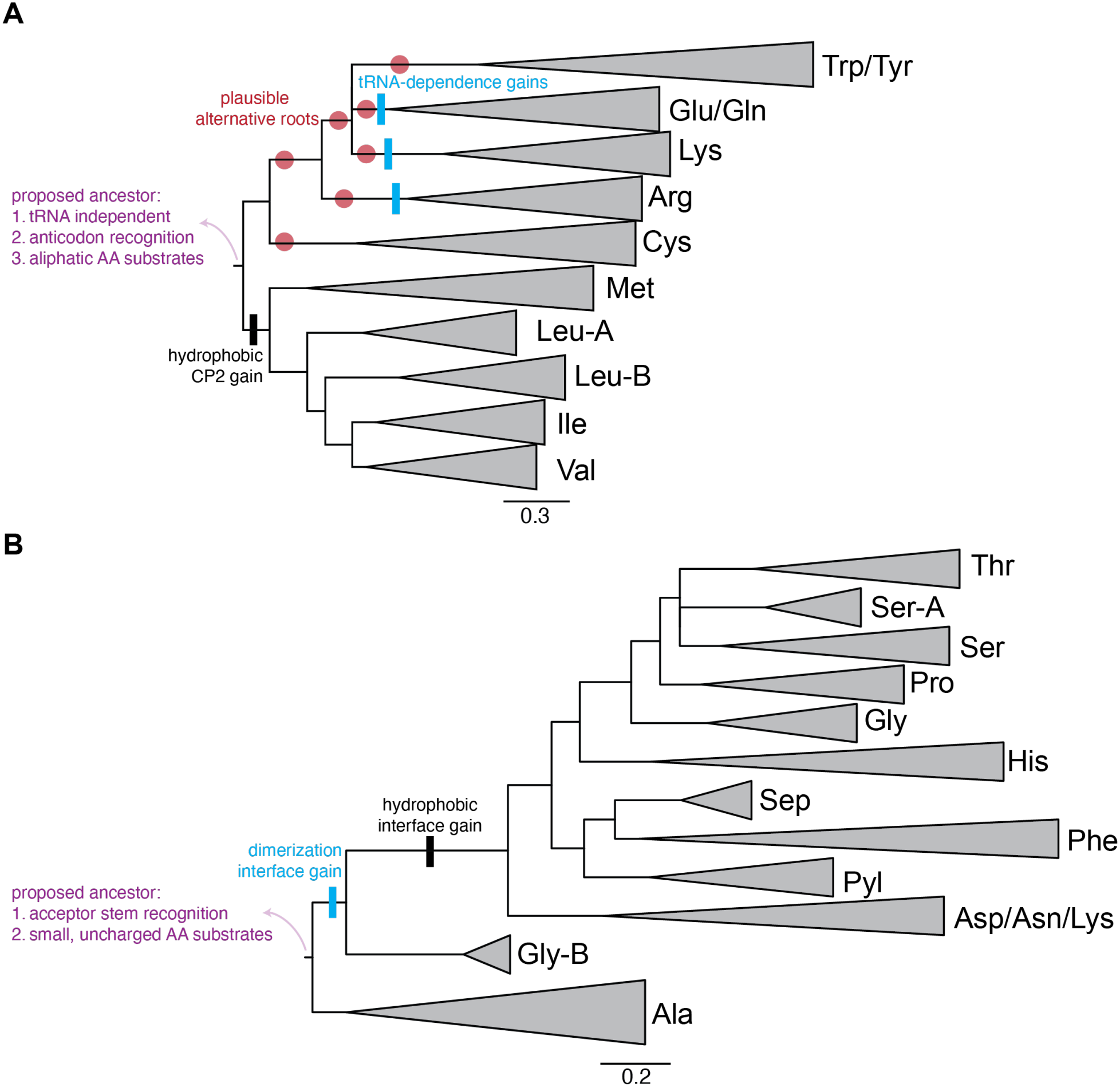
Rooted and collapsed class I and II aaRS phylogenies. **(A)** Class I and **(B)** Class II. Groups are shown as wedges and labeled by the amino acid recognized by each paralog. The poorly supported branches are collapsed. Bars mark the branches on which we infer gains of defined structural and functional characters. Red circles mark plausible alternative root positions. The scale bar represents 3Di substitutions/site.

## Discussion

Here, we have presented a large-scale structural phylogeny of each aaRS class. The alignment quality, moderate branch lengths, high statistical support, and coherence with tRNA-binding domains combined to resolve most phylogenetic relationships within the two classes. Our biophysically grounded rooting procedure identified plausible roots of the two classes, enabling inference of ancestral aaRS characteristics and stimulating hypotheses on how these ancestral proteins were first made.

Our class I topology is congruent with a previously proposed topology^14^, except for the swapping of the GluRS and LysRS-I branches. In both phylogenies, the supports for the respective groupings are low, leaving this part of the tree unresolved. Nevertheless, we favor the topology placing GluRS outside of the LysRS-I and Tyr/TrpRS group because GluRS has the Z structural element within CP1, which is homologous to the element present in all class I aaRS except for LysRS-I and Tyr/TrpRS^14^ (**Figure 6A; Figure S8**). The paraphyly of LeuRS is consistent across all our analyses and has strong support. The most parsimonious explanation for this is an ancient pre-LUCA LeuRS gene duplication, followed by a post-LUCA lineage specific loss of either paralog. Two intriguing implications of this scenario are that LUCA contained two LeuRS copies and that the ancestor of the LIV-RS family specifically charged leucine, with valine and isoleucine specificity emerging through neofunctionalization. The paraphyletic TyrRS that we recover in our tree is likely an error. Nevertheless, this paraphyly is consistent with the recent proposal that TrpRS evolved from a duplication of the archaeal TyrRS^73^, but we lack the statistical support to definitively establish this relationship.

The class II topology we inferred differs significantly from the recently proposed topology^14^ (**Figure 6B**). We infer HisRS as part of the HGPTS-RS group with moderate support, in contrast to the previous grouping of HisRS with SepRS and PheRS. Given the homologous tRNA-binding domain of HGPT-RS, we favor our grouping. The second major topological revision we propose is DKN-RS grouping with Ala/GlyRS-B with moderate support, instead of with GPTS-RS (weakly supported in ref^14^). However, our structural phylogeny does not resolve the relationships within the DKN-RS group, underscoring potential limitations of structural phylogenetics. Given the proposed evolutionary scenario for the origin of AsnRS in the eukaryotic lineage^74^, the branch leading to DKN-RS is almost certainly incorrectly attached within that group, obfuscating the evolutionary scenario that led to LysRS-II. Finally, placement of PylRS with SepRS and PheRS in our structural phylogeny is moderately supported, while amino acid phylogenies place it outside this group also with moderate support, leaving open the question of accurate PylRS placement.

A rooted aaRS phylogeny stipulates a single ancestral protein for each class, bringing up a paradox: how could ancestral aaRS be synthesized in the first place when aaRS are required for protein synthesis? The resolution of this paradox necessarily invokes a previous tRNA charging system that eventually got replaced by aaRS. We favor ribozyme aminoacyl-tRNA synthetases, given the numerous in-vitro selected ribozymes that can catalyze aminoacyl transfer reactions^75–81^. A survey of the substrate scope of various ribozymes revealed a variety of charged, polar, and aromatic functional groups and a pronounced depletion of aliphatic, uncharged groups^82^. Weak RNA binders (aptamers) for aliphatic amino acids have been isolated, but it is unclear whether these could become realistic catalysts^83^. This leads us to speculate that the first protein aaRS charged aliphatic, uncharged amino acids, consistent with our class II root on the AlaRS branch and suggestive of the class I root on the branch between CysRS and the MLIV-RS group.

Our analyses lead us to speculate that genetic code evolution involved an early ribozyme aaRS phase and a late protein aaRS phase, with a transitional intervening phase in which protein aaRSs diversified by gene duplication, adding new amino acids to the code and successively replacing ribozymes that had similar charging specificities. In the early phase, proteins were translated from mRNA using tRNAs charged with amino acids, but this charging could not be executed by aaRS proteins since they did not exist. Rather, it was done by ribozymes that evolved in the primordial RNA World^84^. These ribozyme aaRS must have operated according to some genetic code, because protein aaRS require specific amino acids in specific positions to function. We suggest that this early genetic code contained charged, polar, and/or aromatic amino acids, given the highly polar character of RNA that makes ribozymes. Support for this hypothesis can be found in the high level of conservation of R, G, F, K, S, H, and D in active sites of extant aaRS homologs (>70 % identity across alignment **Table S1**), suggesting that addition of these conserved amino acids into the code must have predated protein aaRS. Once the first protein aaRS were made, the intermediate phase began in which protein aaRS expanded the genetic code and replaced ribozymes. We reason that the ancestral function of protein aaRS was to bind aliphatic, uncharged amino acids and charge tRNAs with them. Ribozymes would have had difficulty recognizing these because they lack polar and aromatic groups, offering a biophysical rationale for the evolution and retention of protein aaRS. This implies that the addition of these amino acids to the code did not occur until the emergence of protein aaRS. The signature structural distinction between proteins and RNA is the presence of a hydrophobic core in the former, which allows them to consistently fold into defined structures that carry out modern biochemical processes. While a core made up of just aromatic hydrophobic amino acids may be sufficient for some jobs, adding aliphatic hydrophobic amino acids would have rapidly expanded the accessible structure space, opening the gates to protein-based extant lifeforms and erasing nearly all traces of the ribozyme-catalyzed world.

## Materials and Methods

### Sequence curation and structure prediction

For each class I paralog, the UniProt *E. coli* sequence was used as a query for BLASTp against Swiss-Prot database using the default parameters; the LysRS-I query was from *A. pernix*. Class II queries were mostly *E. coli* sequences, with additional queries for ProRS (*P. falciparum*), GlyRS (*T. thermophilus*; *A. thaliana* mitochondrial), AspRS (*H. sapiens*), SepRS (*A. fulgidus*), SerRS (*M. barkeri*), PheRS-β (*A. fulgidus*), PheRS-α (*T. volcanium*) and mitochondrial PheRS (*H. sapiens*). We also searched proteomes (**Table S2**) of proposed early-diverging archaea^27^ (Altiarchaea, Micrarchaea, DPANN) and bacteria^28^ (Fusobacteria, DST, Cyano/Margulis). Hits were clustered with CD-HIT^29^ at 50% sequence identity (-c 0.5 -n 3). Structures were predicted with colabfold^30^, retaining the top-ranked model of sequences with mean pLDDT > 90, and converted to 3Di characters with Foldseek^23^.

### Alignment and curation

The 3Di sequences of each class were aligned with MAFFT L-INS-I^31^ using the 3Di substitution matrix^23^. Gaps were transferred to the corresponding amino acid sequences with a custom R script to obtain a 3Di-guided amino acid alignment, in which the KMSKS region was subsequently realigned with MAFFT. Entries that were not aaRSs, or that lacked HIGH and KMSKS (class I) or motifs I-III (class II), were removed, leaving 1,034 class I and 738 class II sequences. Aligned blocks were inspected manually in Geneious. The LeuRS-B editing domain, whose position differs from other class I homologs because of an established recombination event^85^, was moved to follow the order of homologous elements in related aaRS, and the sequences were realigned. The AlaRS editing domain, which has no evidence of homology to class II catalytic domain, was found aligned to the catalytic domains of other class II paralogs, so it was removed prior to realignment. The boundaries of the insertion shared by Asp, Asn and LysRS-II (IIb IM1 ref^38^) were ambiguous because both the catalytic domain and the insertion contain a beta-sheet that is part of the catalytic domain stack of sheets, complicating the alignment of catalytic domain sheet 3 in these paralogs. We followed the boundaries established in ref^38^ and adjusted the alignment accordingly. Spurious alignments of non-homologous elements outside the catalytic domain were removed to give an isolated catalytic domain alignment per class. The catalytic domain alignment was then curated using the following criterion: a column was retained only if it had non-gap characters in at least one paralog and in at least 20% of the sequences of another paralog. This procedure ensures that any potentially informative columns for the resolution of paralog relationships are kept.

### Alignment entropy

Per-column Shannon entropy was calculated using H = −Σ pᵢ log₂ pᵢ, where pᵢ is the frequency of character i among non-gap characters in the column. To color structures in Figure 1, entropy was mapped onto the sequence of one entry per class (ArgRS Swiss-Prot: A0L5I2.1; HisRS Swiss-Prot: A5F9R5.1), gap positions were removed, and the values were loaded as B-factors and colored in PyMOL. Residues at positions with >50% gaps in the entropy calculation are colored green.

### Phylogenetic inference

ModelFinder^32^ in IQ-TREE 2 ref^34^ was run on curated alignments, with -MFP for amino acid alignments and -m MFP -mset Q.3Di.AF^25^ -mrate E,I,G,I+G for 3Di alignments. By BIC, the best models were Q.3Di.AF+I+G4 (class I) and Q.3Di.AF+G4 (class II) for 3Di, and Q.pfam+F+I+R10 (class I) and Q.pfam+R6 (class II) for amino acids. Trees were searched with RAxML-NG^33^ using SPR using default parameters, and the ML trees were refined by NNI in IQ-TREE 2. SH-aLRT^36^ support used 10,000 replicates. TBE^35^ support calculation used ≥250 Felsenstein bootstrap replicates in RAxML-NG (commands: --bs-trees; --tbe).

### tRNA-binding domain alignments and partitioned analyses

For class I, the tRNA-binding domain of each paralog was taken as the alignment region C-terminal to the KMSKS motif, and homologous domains were extracted separately: CRIMVL (Cys, Arg, Ile, Met, Val, Leu), EK (bacterial Glu and LysRS-I) and YW (Tyr, Trp). The anticodon-binding domain of archaeal GluRS and GlnRS, which has no clear homology to other class I domains, was excluded. For class II, HGPT (His, Gly, Pro, Thr) and DKN (Asp, Asn, LysRS-II) were delimited by inspecting predicted structures and marking the alignment columns each domain spans. Domains were aligned separately (MAFFT L-INS-I, 3Di matrix) and minimally curated by hand. Each domain alignment was concatenated with the catalytic domain alignment as its own partition, with sequences lacking a domain treated as missing data in that partition. Partitioned analyses used IQ-TREE 2 with -Q, Q.3Di.AF with the rate model chosen per partition by ModelFinder, NNI search from the 20 best starting parsimony trees, and 10,000 SH-aLRT replicates. The HGPT tree (Fig. S6) was a single-partition analysis.

### Hydrophobic ratchet analyses

Analyses were adapted from ref^49^. Structures were obtained from the PDB (Table S3). For class II, one dimer was extracted from each biological assembly, and only the first subunit was analyzed for interface and exposed sites. Only standard amino acid atoms were retained; waters, ligands, ions and nucleic acids were removed. SASA was calculated per residue with the Shrake-Rupley algorithm^86^ in Biopython (1.4 Å probe, 960 points per atom). Relative SASA was SASA divided by the Gly-X-Gly maximum^87^. Exposed sites had relative SASA >20% in the dimer, and interface sites had a SASA in the dimer more than 10% lower than in the isolated subunit. Hydrophobic residues were C, F, I, L, M, V and W, and the hydrophobic fraction was hydrophobic residues divided by total residues in the set. Small Interface (SI) sites were interface sites within the ranges in Table S3B. For CP2, exposed sites were defined as above in the full chain, and CP2 contact sites (ranges in Table S3A) were CP2 residues whose SASA decreased by more than 10% in the full chain relative to the CP2 segment alone.

## Supporting information

Alignments_trees

## Acknowledgements

We are grateful to the Thornton laboratory, and Profs. Georg K.A. Hochberg, Joseph A. Piccirilli, Jack W. Szostak, and John D. Sutherland for helpful discussions.

