## Supplementary Information for "Structural phylogenies of aminoacyl-tRNA synthetases illuminate their ancestral properties"

### Potentially polarizable characters informative for rooting

We considered a character from **Figure S7** polarizable if functional or structural considerations allow us to argue that one direction of change is implausible. MLIV-RS refers to MetRS, LeuRS, IleRS and ValRS; RKEQ-RS to ArgRS, LysRS-I, GluRS and GlnRS; EQRCMLIV-RS to GluRS, GlnRS, ArgRS, CysRS and MLIV-RS; and KYW-RS to LysRS-I, TyrRS and TrpRS.

#### Class I

<u>Informative for rooting:</u>

- CP2. CP2 is a structural feature in the MLIV-RS clade that covers a hydrophobic patch on the surface of the catalytic domain and is essential for amino acid activation in LeuRS[1,2]. Its hydrophobic character, functional importance, and conserved presence in four paralogs makes it informative: roots inside the MLIV-RS clade would require an implausible loss of CP2.
- tRNA-dependence of aminoacyl-adenylate formation. This character is found in RKEQ-RS. Given its distribution on the phylogeny and abundance of literature on the mechanism in paralogs, we considered it as a polarizable and informative character.
- Dimer interface: only present in Tyr and TrpRS, which are obligate dimers. This character was useful only to exclude the root on either the Tyr or TrpRS branches, because this would imply the implausible loss of the dimer interface. This loss is implausible because of the established asymmetry of catalysis in these dimeric aaRS and tRNA binding across both subunits, which indicate a level of entrenchment and functional interdependence that is difficult to reverse.

<u>Uninformative for rooting:</u>

- CP3, Editing and ZF. CP3 is a surface insertion C-terminal to the editing domain in ValRS, IleRS and LeuRS-B, and the editing domain is a large insertion in ValRS, IleRS and LeuRS that performs post-transfer editing. The zinc finger (ZF) is present in MLIV-RS and lies close to the catalytic domain. Modifying its cysteines abolishes activity in MetRS and IleRS[3]. The distribution of each is nested within CP2, so any root they would exclude is already excluded by CP2, and we did not consider them further.

- tRNA-binding domains (CRIMVL, EK, YW). Their distribution is consistent with replacement of one domain by another in either direction, so they do not exclude any root.
- Z structural element: this insertion module is present between the two halves of the Rossmann-like catalytic domain fold in EQRCMLIV-RS and not in KYW-RS. We investigated its polarizability by examining structures where Z was present or absent. We found that although KYW-RS lack the Z element, they contain analogous structural elements that apparently serve the same structural role as Z: to anchor one of the helices of the catalytic domain (**Figure S8**). K contains a non-homologous insertion here, while Tyr and TrpRS dimerize here, containing a surface that reciprocally anchors the catalytic domain helix in each monomer subunit. Due to the ubiquity of this anchoring by different mechanisms, we could not polarize the Z character.

### Class II

#### Informative for rooting:

- Dimer motif 1 interface: present in all class II aaRS, except AlaRS. Given its phylogenetic distribution and importance for catalytic activity, we considered this character polarizable.
- Small interface (SI): present in all class II aaRS, except Ala and GlyRS-B. Due to its phylogenetic distribution, importance for dimerization, and hydrophobic character, we considered it polarizable.

#### Uninformative for rooting:

- tRNA binding domains ATL, DKN, and HGPT were not informative for rooting for the same reasons as class I tRNA binding domains.

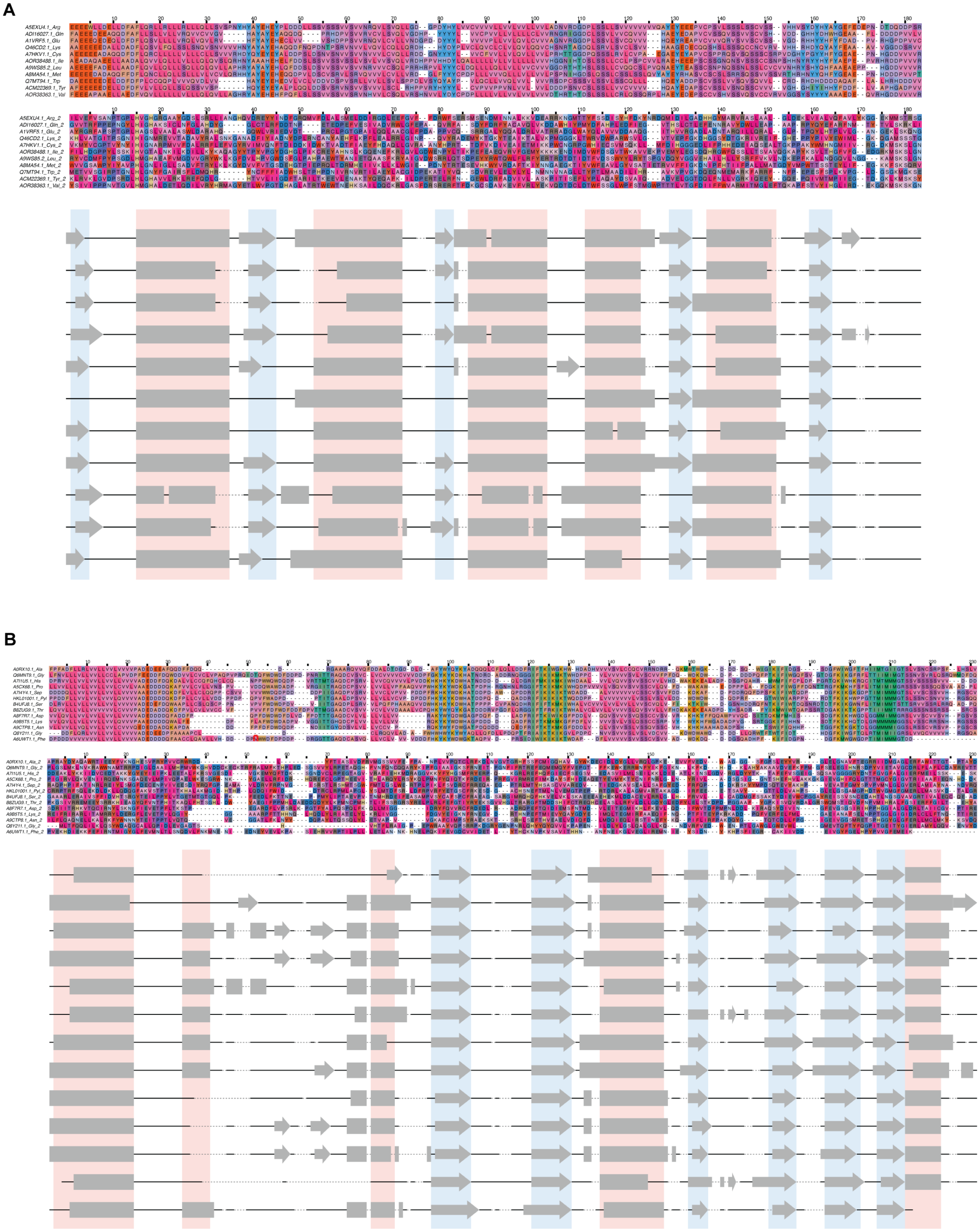



**Figure S1. Curated aaRS catalytic domain alignments recapitulate the conserved structural core.** Sections of the curated alignments of (**A**) Class I and (**B**) Class II aaRS catalytic domains, shown as 3Di structural characters (top) and amino acids (middle) in Jalview. Only sections of the curated alignments are shown for clarity purposes. The full curated alignment used for phylogenetic inference is provided in Supplementary Data. The amino acid alignment was generated by enforcing the 3Di alignment onto the amino acid sequences. 3Di characters are colored with a custom palette based on the 3Di substitution matrix, and amino acids are colored with the "gecos sunset" scheme. Below each alignment, the secondary structure of each sequence, taken from its predicted structure, is displayed in alignment coordinates, with helices as rectangles and β-strands as arrows. Pink and blue shading marks alignment columns corresponding to conserved helices and β-strands, respectively. **A**, $n = 11$ arbitrary sequences; **B**, $n = 13$.

**A**

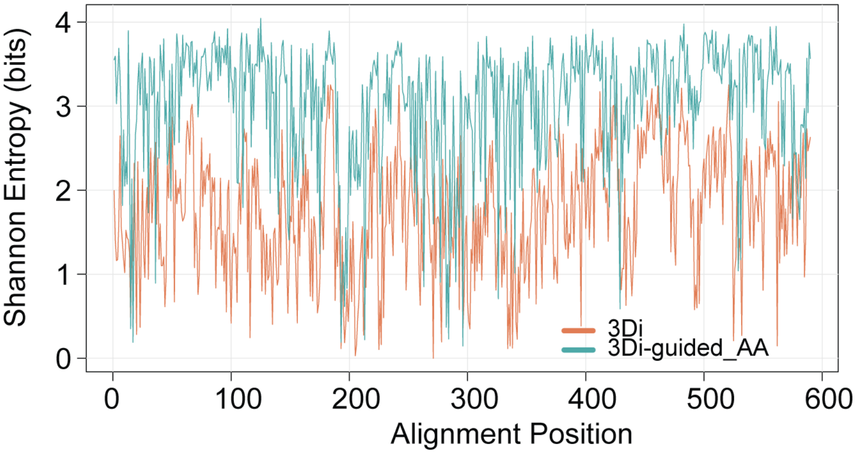


**B**

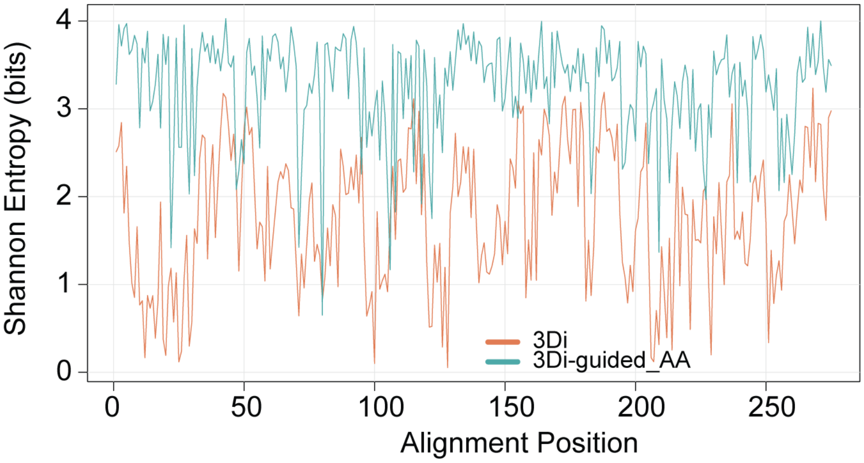


**Figure S2. Shannon entropy of aaRS catalytic domain alignments.** Per-position Shannon entropy (bits) across the final curated **(A)** Class I and **(B)** Class II alignments used for phylogenetic inference, calculated for the 3Di alignment (orange) and the 3Di-guided amino acid alignment (teal). The amino acid alignment was generated by enforcing the 3Di alignment onto the amino acid sequences. Lower entropy indicates greater conservation at a position.

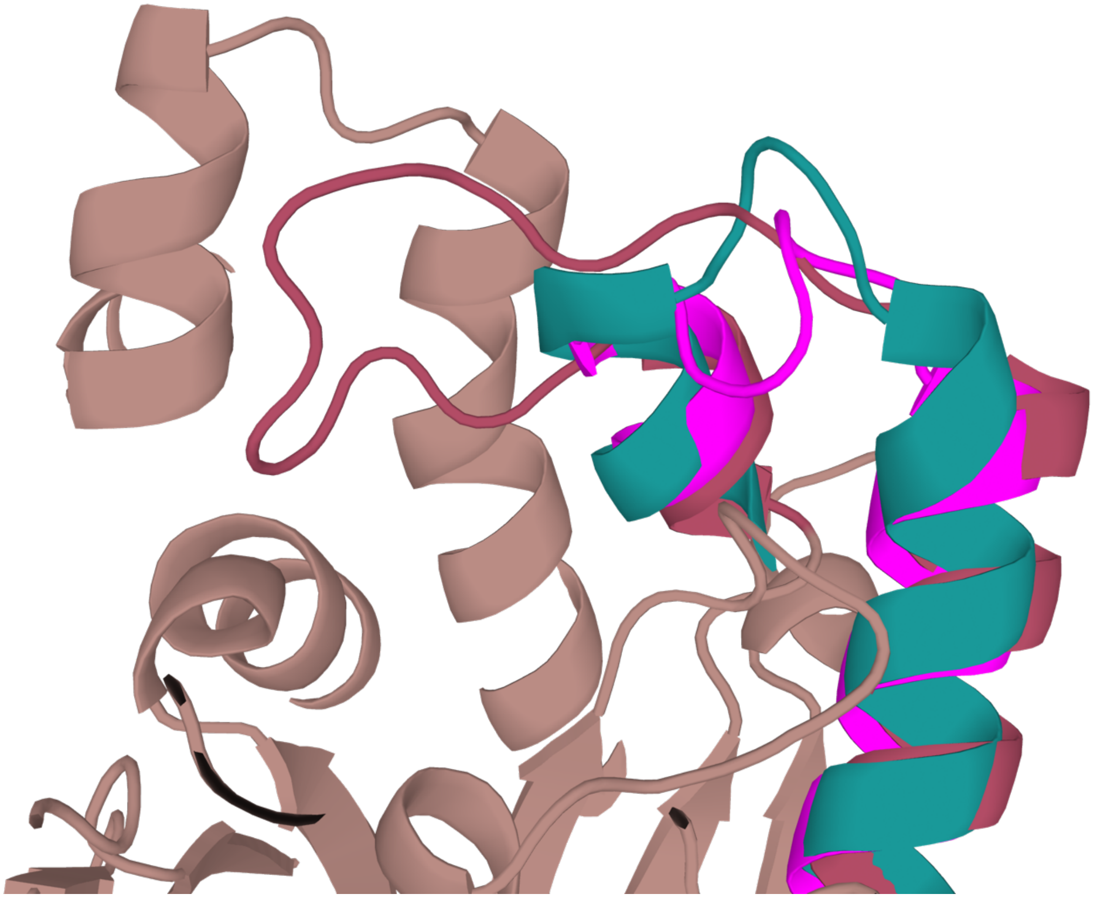

**Figure S3. Unusual structure of basally branching archaeal TyrRS.** Deep salmon is the predicted structure of the usual TyrRS (swiss-prot ID: A1QZF9.1) catalytic domain with the helix and loop of interest highlighted in deep red. In magenta and teal are shown only the helix and short loop of the unusual TyrRS (GenBank: RLG20396.1) and TrpRS (GenBank: ABS60739.1), respectively.

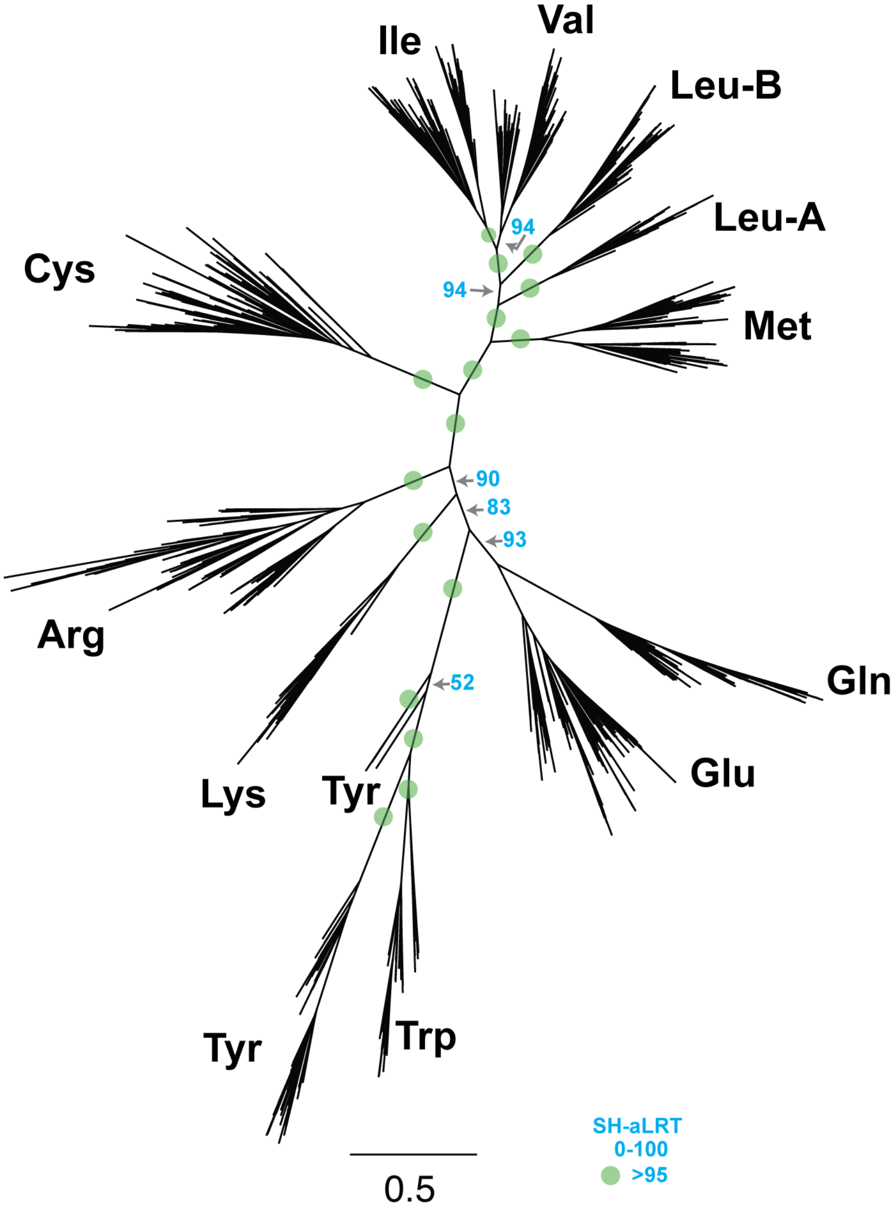


**Figure S4. Combined 3Di phylogeny of the class I catalytic domain and differentially conserved tRNA binding domains.** Alignments of the catalytic domain and each of the three partially conserved tRNA binding domains (CRIMVL, EK, and YW) were concatenated, followed by phylogenetic inference using a separate partition for each domain. Scale bar units are 3Di changes per site.

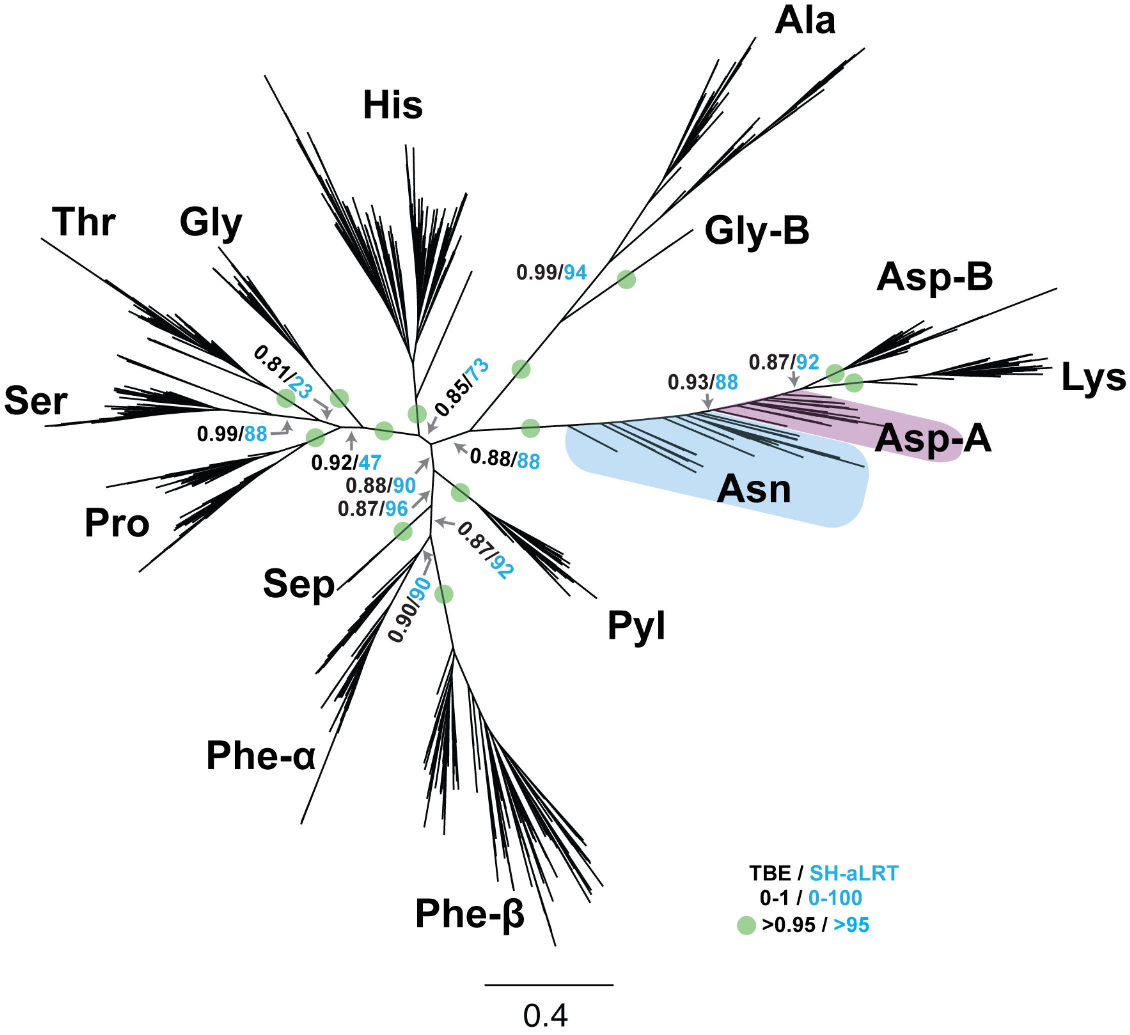


**Figure S5. Combined 3Di phylogeny of the class II catalytic domain and differentially conserved tRNA binding domains.** Alignments of the catalytic domain and each of the two partially conserved tRNA binding domains (HGPT and DKN) were concatenated, followed by phylogenetic inference using a separate partition for each domain. Scale bar units are 3Di changes per site.

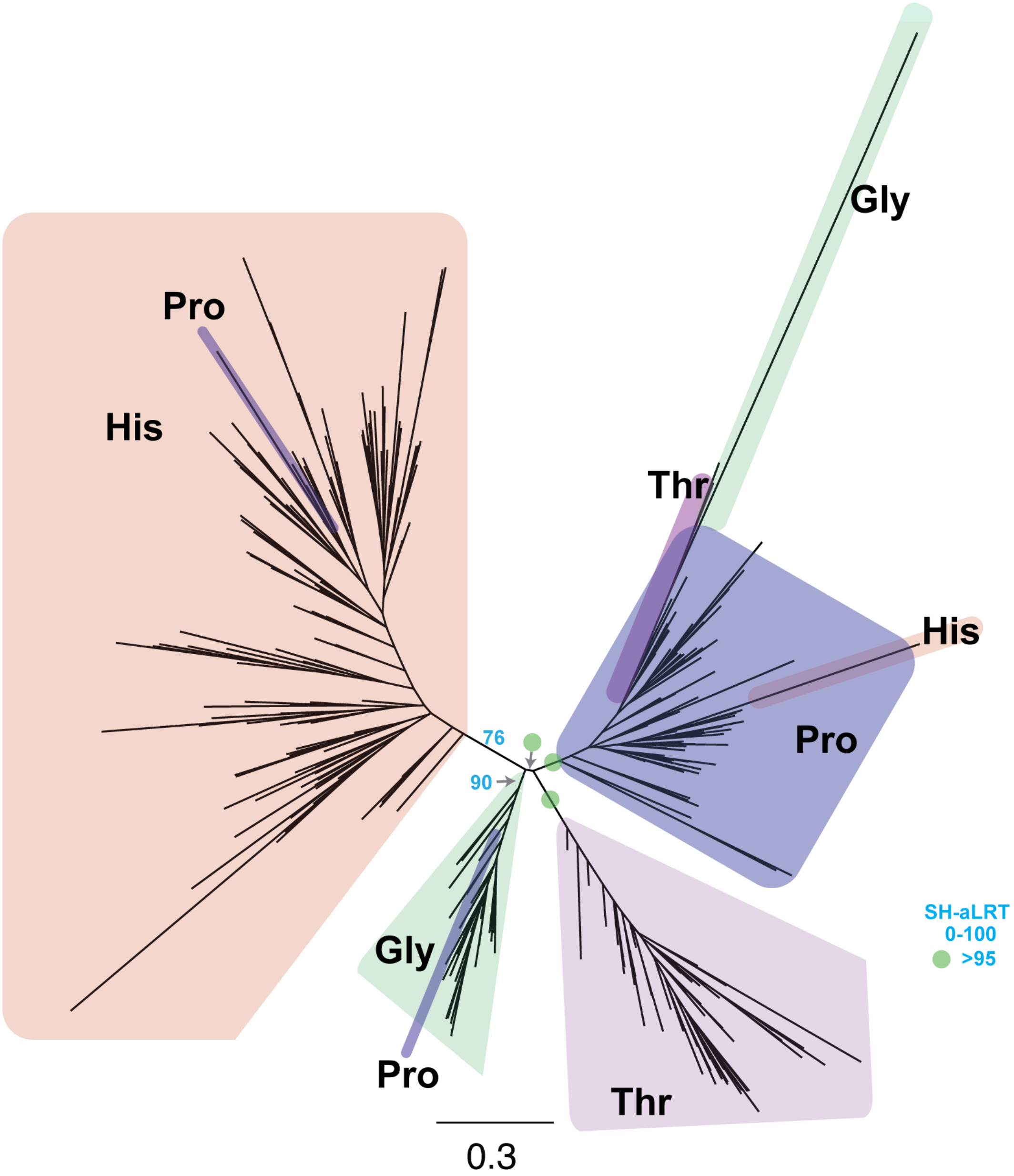


**Figure S6. 3Di maximum likelihood phylogeny of the HGPT tRNA binding domain.** The color scheme mirrors the color scheme used for the paralogs in Figure 3. Scale bar units are 3Di changes per site.

**A**

| | CP3 | Editing | CP2 | ZF | tRNA-dep | CRIMVL | EK | Z | Z analog | YW | Dimer interface |
|---|---|---|---|---|---|---|---|---|---|---|---|
| Ile | + | + | + | + | | + | | + | | | |
| Val | + | + | + | + | | + | | + | | | |
| Leu-B | + | + | + | + | | + | | + | | | |
| Leu-A | | + | + | + | | + | | + | | | |
| Met | | | + | + | | + | | + | | | |
| Cys | | | | | | + | | + | | | |
| Arg | | | | | + | + | | + | | | |
| Lys | | | | | + | | + | | + | | |
| Glu | | | | | + | | + | + | | | |
| Gln | | | | | + | | | + | | | |
| Tyr | | | | | | | | | | + | + |
| Trp | | | | | | | | | | + | + |

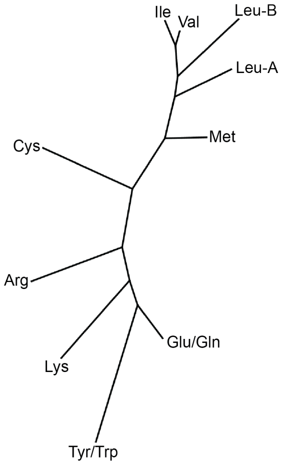



**B**

| | Dimer interface | Small interface | ATL domain | DKN domain | HGPT domain |
|---|---|---|---|---|---|
| Ala | | | + | | |
| Gly-B | + | | + | | |
| Asp | + | + | | + | |
| Asn | + | + | | + | |
| Lys | + | + | | + | |
| His | + | + | | | + |
| Gly | + | + | | | + |
| Pro | + | + | | | + |
| Thr | + | + | | | + |
| Ser | + | + | | | |
| Pyl | + | + | | | |
| Sep | + | + | | | |
| Phe | + | + | | | |

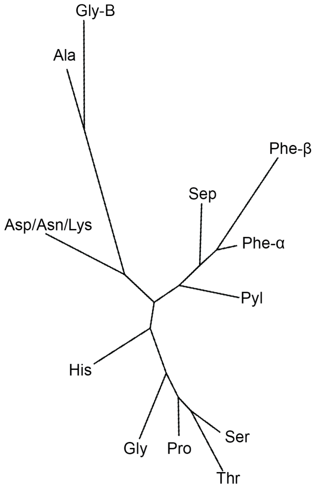



**Figure S7. Mapping of structural and functional elements on phylogenies.** Class I **(A)** and Class II **(B)** element mapping in table format on the top, and the associated phylogenies on the bottom. Only elements that are shared among two or more paralogs are mapped.

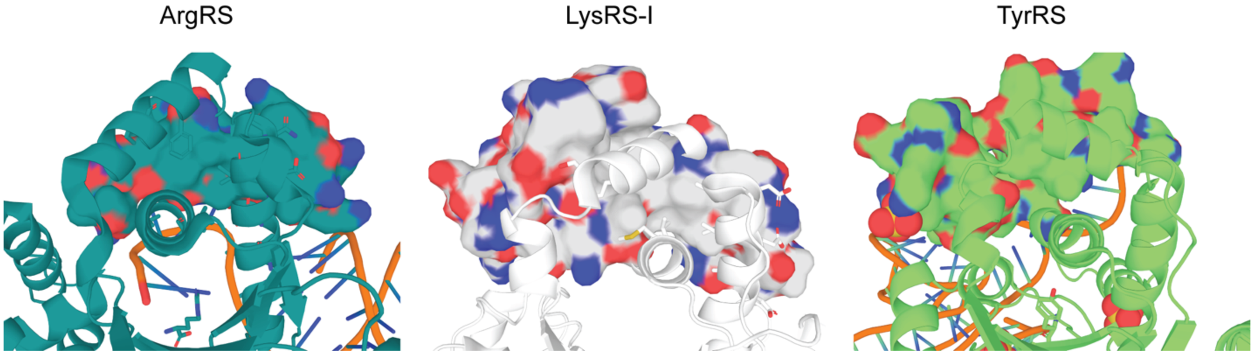



**Figure S8. Z and related structural elements anchor the active site in analogous ways.** The analogous structural elements are shown as surfaces, colored by element, to show the hydrophobic interface that forms the roof over the active site. ArgRS contains the partially conserved Z element, LysRS-I contains a non-homologous element, and Tyr/TrpRS contain the dimeric interface in this location.

**Table S1. Conservation of amino acids across (A) class I and (B) class II alignments.** Shown are only alignment positions at which the major amino acid has > 70 % identity. Positions containing > 10 % gaps were excluded from analysis.

**A**

| Column | Major_aa | Pct_identity |
|---:|:---|---:|
| 17 | G | 97.78 |
| 15 | H | 95.65 |
| 848 | S | 86.07 |
| 781 | G | 82.5 |
| 849 | K | 81.14 |
| 523 | D | 80.83 |
| 846 | K | 77.96 |
| 783 | D | 71.95 |
| 852 | G | 70.16 |

**B**

| Column | Major_aa | Pct_identity |
|---:|:---|---:|
| 322 | R | 83.24 |
| 142 | R | 82.99 |
| 39 | G | 77.72 |
| 165 | F | 76.2 |
| 318 | G | 71.08 |

**Table S2. Early-diverging archaeal and bacterial proteomes searched for aaRS homologs.**

| Domain | Group | Organism | NCBI taxid |
| --- | --- | --- | --- |
| Archaea | Micrarchaea | Candidatus Micrarchaeum sp. | 2282148 |
| Archaea | Micrarchaea | Candidatus Fermentimicrarchaeum limneticum | 2795018 |
| Archaea | Micrarchaea | Candidatus Mancarchaeum acidiphilum | 1920749 |
| Archaea | Micrarchaea | Candidatus Micrarchaeota archaeon | 2250274 |
| Archaea | DPANN | Candidatus Pacearchaeota archaeon | 2026773 |
| Archaea | DPANN | Candidatus Woesearchaeota archaeon | 2026803 |
| Archaea | DPANN | Candidatus Nanohalobium constans | 2565781 |
| Archaea | DPANN | Candidatus Forterrea multitransposorum CG_2015-17_Forterrea_25_41 | 2107591 |
| Archaea | DPANN | Candidatus Iainarchaeota | 743725 |
| Archaea | DPANN | Nanobdella aerobiophila | 2586965 |
| Archaea | DPANN | Candidatus Nanopusillus acidilobi | 1577684 |
| Archaea | DPANN | Nanoarchaeum equitans Kin4-M | 228908 |
| Archaea | Altiarchaea | Candidatus Altarchaeota | 2582935 |
| Bacteria | Fusobacteria | Streptobacillus moniliformis DSM 12112 | 519441 |
| Bacteria | Fusobacteria | Cetobacterium somerae ATCC BAA-474 | 1319815 |
| Bacteria | Fusobacteria | Ilyobacter polytropus DSM 2926 | 572544 |
| Bacteria | Fusobacteria | Fusobacterium ulcerans ATCC 49185 | 469617 |
| Bacteria | Fusobacteria | Fusobacterium vincentii ChDC F8 | 1307427 |
| Bacteria | Fusobacteria | Fusobacteria bacterium ZRK30 | 2970471 |
| Bacteria | DST | Thermovirga lienii DSM 17291 | 580340 |
| Bacteria | DST | Pyramidobacter sp. YE332 | 3068894 |
| Bacteria | DST | Aminobacterium colombiense DSM 12261 | 572547 |
| Bacteria | DST | Thermanaerovibrio acidaminovorans DSM 6589 | 525903 |
| Bacteria | DST | Athalassotoga saccharophila | 1441386 |
| Bacteria | DST | Oceanotoga sp. DSM 15011 | 2984951 |
| Bacteria | DST | Petrotoga mobilis SJ95 | 403833 |
| Bacteria | DST | Thermotoga neapolitana DSM 4359 | 309803 |
| Bacteria | DST | Fervidobacterium nodosum Rt17-B1 | 381764 |
| Bacteria | DST | Meiothermus taiwanensis WR-220 | 1339250 |
| Bacteria | DST | Deinococcus radiodurans | 1299 |
| Bacteria | DST | Truepera radiovictrix DSM 17093 | 649638 |
| Bacteria | Cyano/Margulis | Candidatus Wirthbacteria bacterium CG2_30_54_11 | 1817892 |
| Bacteria | Cyano/Margulis | Candidatus Melainabacteria bacterium MEL.A1 | 1899017 |
| Bacteria | Cyano/Margulis | Moorena producens PAL-8-15-08-1 | 1458985 |

**Table S3. Structures used in the hydrophobic ratchet analyses. (A)** Class I IleRS, LeuRS, MetRS and ValRS structures used to quantify the hydrophobic fraction of CP2 contact sites in Figure 4B (n = 13). **(B)** Class II dimeric aaRS structures used to quantify the hydrophobic fraction of the small interface (SI) in Figure 5B (n = 17).

**A**

| PDB ID | CP2 start | CP2 end |
| --- | --- | --- |
| 1GAX | 362 | 398 |
| 1PFY | 193 | 227 |
| 4EG3 | 408 | 445 |
| 1RQG | 191 | 225 |
| 2CT8 | 165 | 202 |
| 1WKB | 470 | 504 |
| 4AQ7 | 194 | 226 |
| 1OBH | 195 | 226 |
| 9WQT | 419 | 455 |
| 8WNI | 432 | 465 |
| 9WQS | 419 | 455 |
| 1ILE | 408 | 441 |
| 8C9D | 405 | 440 |

**B**

| PDB ID | SI start | SI end |
| --- | --- | --- |
| 8TC7 | 282 | 297 |
| 1X54 | 166 | 187 |
| 9M5O | 353 | 371 |
| 1L0W | 182 | 197 |
| 2ZT5 | 226 | 246 |
| 1HTT | 67 | 81 |
| 3HRI | 103 | 124 |
| 8XP4 | 279 | 298 |
| 6HCU | 288 | 305 |
| 3IG2 | 547 | 561 |
| 30XM | 232 | 262 |
| 7U0R | 86 | 118 |
| 6R1M | 197 | 237 |
| 8P1Z | 204 | 236 |
| 4HWT | 409 | 441 |
| 1EVL | 297 | 329 |
| 8T5N | 143 | 160 |
